# A cyclic nucleotide-binding receiver domain protein regulates ion transport for antiphage defence

**DOI:** 10.64898/2026.12.11.773269

**Authors:** Niels Schneberger, Benjamin J. Bruce, Sabine Grüschow, Shirley Graham, Samantha J. Pitt, Malcolm F. White

**Affiliations:** Biomedical Sciences Research Complex, School of Biology, University of St Andrews, UK; Biomedical Sciences Research Complex, School of Medicine, University of St Andrews, UK

**Author notes:** Correspondence to Niels Schneberger or Malcolm F. White.

## Abstract

CRISPR-Cas provides prokaryotes with adaptive immunity against mobile genetic elements, such as plasmids or viruses. In type III CRISPR, the detection of foreign transcripts initiates the production of cyclic oligoadenylate (cOA) second messengers to activate accessory effector proteins. Most studied effectors are cytoplasmic proteins which bind cyclic tetra-or hexaadenylate using a CRISPR-associated Rossmann fold (CARF) or related SAVED domain, resulting in allosteric activation of an enzymatic domain. These typically degrade key biomolecules, resulting in growth arrest. Membrane-associated effectors have also been characterised, but their modes of action remain poorly understood.

Here we focus on the distinctive, CRISPR-associated effector Cam2. Structural characterisation reveals a novel class of cyclic oligonucleotide-binding domain based on a receiver-like fold commonly associated with two-component signal transduction systems. Binding of cyclic triadenylate (cA_3_) to the trimeric receiver domain of Cam2 results in conformational changes resulting in ion channel activity and disruption of membrane integrity. Our findings highlight how conserved structural folds can be repurposed for distinct cellular processes, revealing an unexpected connection between bacterial two-component signal transduction and CRISPR immunity.

## Introduction

Bacteria are under constant threat from mobile genetic elements (MGEs) and have evolved different immune mechanisms to help them survive in this environment ^1,2^. CRISPR-Cas systems provide an adaptive immune response by incorporating fragments of foreign genetic material into CRISPR arrays in the host genome. These CRISPR spacers can be used to detect invaders and direct the interference process ^3^. In type III CRISPR systems, the Csm- or Cmr multi-subunit ribonucleoprotein interference complex detects the transcription products of MGEs, activating the Cas10 subunit. Cas10 can degrade ssDNA non-specifically using its HD-nuclease domain, produce cyclic oligonucleotide species (cOAs) using its cyclase domain, or do both ^4–7^. However, cyclase activity predominates in the Cas10 family ^8^, demonstrating the importance of cOA signalling in type III CRISPR-Cas. Ancillary effector proteins, which are often encoded within the same operon as the interference complex, are typically activated by binding the cyclic nucleotide second messengers produced by Cas10. Many type III effector proteins contain a CRISPR-associated Rossmann fold (CARF) domain or a SAVED (SMODS-associated and fused to various effector domains) domain to bind cOAs ^9^.

In recent years, a variety of effector mechanisms have been characterised, ranging from DNA- or RNA-degradation and transcriptional regulation to membrane depolarisation ^10–15^. These diverse cellular responses are thought to ensure population-level survival by triggering metabolic dormancy or programmed cell death ^15,16^. Comparative genomic analyses have identified membrane-associated effector proteins as a recurring feature of type III CRISPR-Cas systems ^8,17,18^. The majority of characterised type III membrane effectors contain canonical CARF domains for cA4 sensing ^13,19,20^, while Csx23 uses a distinct domain architecture to bind cA4, and CorA-like effectors use a pentameric sensing domain to bind the signalling molecule SAM-AMP ^14,21^. Structural studies have provided insights into the architectures of these effectors, and the cOA-induced conformational changes have also been investigated using EPR spectroscopy ^14^. In some cases, effects on membrane integrity have been demonstrated *in vivo* ^13,19,20^. Overall though, we lack a complete understanding of molecular mechanisms and diversity of this important class of immune effector.

Here, we characterise Cam2, a cOA-responsive CRISPR-associated membrane effector containing a receiver-like structural fold typically found in two-component signal transduction systems ^22^. We demonstrate that Cam2 is a functional type III CRISPR immune effector which specifically binds cA3 at an allosteric site. Activation of the homo-trimeric protein complex disrupts the membrane integrity and ultimately triggers bacterial growth arrest. Upon Cam2 activation *in vivo*, we observed compromised membrane integrity using fluorescence microscopy. Furthermore, we could link this phenotype to cA3-dependent ion channel activity in artificial lipid bilayers *in vitro*. Overall, our findings provide key mechanistic insights into how CRISPR associated membrane proteins link cOA-sensing to membrane disruption that ultimately causes bacterial growth defects. In addition, this study reveals an unexpected functional connection between two-component signal transduction and bacterial immunity, demonstrating how receiver-like domains can be repurposed as second-messenger sensors in immune effector proteins.

## Results

### Cam2 is a functional type III CRISPR immune effector *in vivo*

The CRISPR-associated membrane protein 2 (Cam2) was observed in type III CRISPR loci of various *Cyanobacteriota* and *Actinomycetota* in a 2024 bioinformatics study ^8^ (**Figure 1A**). To investigate the structure and function of this CRISPR membrane effector, we selected three different orthologues from the type III CRISPR loci of both Gram-positive (**Figure 1B**) and Gram-negative (**Figure 1C, D**) organisms. For the variant from the uncultured *Actinomyces* sp., *Ac*Cam2 (UniParc ID: UPI0001F15A61), the DeepTMHMM online tool ^23^ predicted two transmembrane helices (TMs). However, for the orthologues from Gram-negative organisms, *Marinomonas mediterranae* and *Teredinibacter turnerae* (*Mm*Cam2, UniParc ID: UPI0002013EB4 and *Tt*Cam2, UniParc ID: UPI0003806D2F), only one TM was predicted (**Figure 1B-D).**

**Figure 1.**
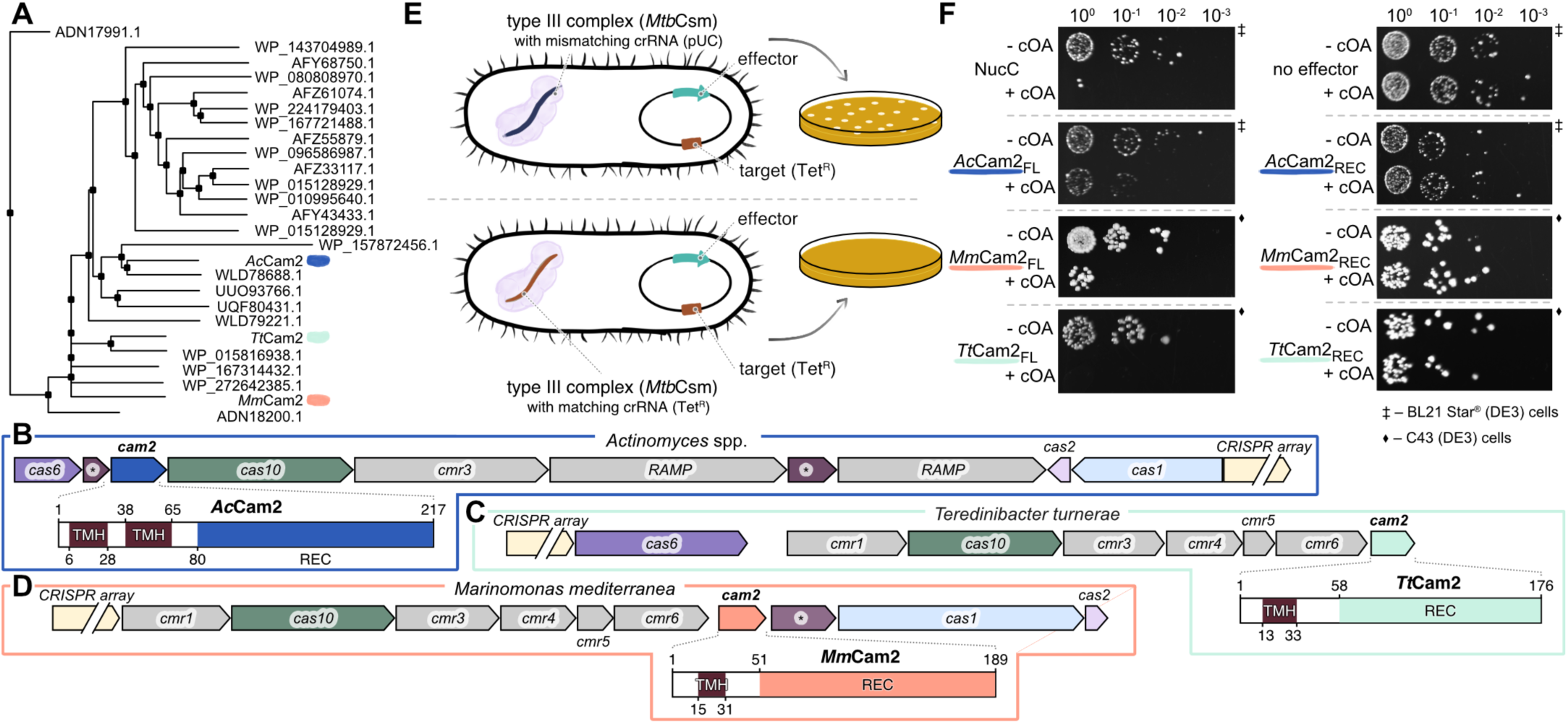
The type III CRISPR membrane effector Cam2 is active *in vivo*. **A)** A phylogenetic tree showing all the organisms in which we identified a Cam2-encoding gene. The sequences chosen for our experiments are highlighted. **B)** The *Actinomyces* spp. genome encodes a full type III CRISPR system, Cam2 (royal blue) as well as two hypothetical proteins (*, dark purple). It also includes CRISPR adaption machinery and a CRISPR array. The Cam2 sequence is magnified, and the predicted protein architecture is annotated. **C)** The same as in B) but for *T. turnerae*. **D)** As in B) and C) but for *M. mediterranea*. The colour scheme was kept consistent throughout all three CRISPR loci. Only the colour for Cam2 varies. **E)** Schematic explaining the experimental setup for the plasmid challenge assay. Cells expressing an *Mtb*Csm interference complex and Cas6, as well as a non-targeting crRNA (upper panel) or a targeting crRNA (lower panel), were transformed with an effector plasmid. When the system was active, a significantly reduced number of transformants was observed in the lower panel compared to the upper panel, which is a negative control. **F)** In the plasmid challenge assay significantly fewer transformants were observed in an active system (+cA3) than in a negative control (-cA3). NucC was used as a positive control effector (top left), and an empty vector control was included as a negative control (top right). The bacterial cultures were spotted onto the agar plate in a tenfold dilution series. All three Cam2 homologues were included as full-length (FL) and soluble domain-only constructs (REC).

To validate the functionality of Cam2 *in vivo*, we designed and cloned synthetic genes for the three orthologues into the pRATDuet plasmid for expression in *E. coli* ^24^. This was coupled with expression of the *Mycobacterium tuberculosis* (*Mtb*) type III CRISPR interference complex (Csm1-5) from one plasmid and *Mtb*Cas6 and a mini CRISPR array from a second plasmid, as described previously ^24^ (**Figure 1E**). When the crRNA matches a part of the tetracycline selection marker of pRAT-Duet, Cas10 synthesises cOA molecules, activating the effector. This leads to fewer transformants when the system is active.

Cells were transformed with different pRAT-Duet effector plasmids (**Figure 1F**). The cA_3_-activated *Vme*NucC effector ^25^ was included as a positive control and an empty vector as negative control. All three Cam2 full-length (Cam2_FL_) constructs showed a reduced number of colonies when crRNA and target matched, but not when the crRNA did not match the target. This suggested that Cam2 is tolerated by the cells without showing toxicity when inactive but prevents cell growth when activated. Notably, the effect was significantly more pronounced for Cam2 of Gram-negative origin (*Mm*Cam2, *Tt*Cam2) than for *Ac*Cam2. Furthermore, we could observe that the transmembrane domains were essential for activity, since activation of constructs which missing the N-terminal TMs (Cam2_REC_) did not affect colony growth.

### Cam2 selectively binds cyclic tri-adenylate and forms a homo-trimeric complex

We cloned Cam2 full-length (Cam2FL) and soluble domain-only (Cam2REC) constructs for expression of all three orthologues in *E. coli*. All constructs contained a C-terminal, non-cleavable His6 sequence in an IPTG-inducible pEV5HisTEV plasmid ^26^. We tested the small-scale expression and purification of all three constructs in different *E. coli* cell types, but only *Ac*Cam2 could be overexpressed and purified satisfactorily (**SI Figure 1**). Consequently, all subsequent *in vitro* experiments and structural studies were conducted using *Ac*Cam2.

To investigate cOA-binding by Cam2, we utilised an electrophoretic mobility shift assay (EMSA). As Cam2 co-occurs with genes encoding NucC or SAVED-CHAT proteins ^8^, which are both known to be activated by cA3 ^10,27^, we first tested for cA3-binding by Cam2 using radiolabelled [^32^P]-cA3. This was produced *in vitro* by a cA3-specific minimal CRISPR polymerase mCpol, which is part of the *Cylindrospermum stagnale* type II Panoptes system ^28^. We observed that full-length *Ac*Cam2 binds cA3, significantly shifting the radioactive [^32^P]-cA3 signal at nanomolar protein concentrations, suggesting high-affinity binding (**Figure 2A**). cA3 was also bound by the C-terminal soluble domain-only construct of Cam2 (Cam2REC), but only at higher protein concentrations, suggesting a weaker binding affinity compared to the full-length protein (**Figure 2B**). We further explored the ligand specificity of Cam2 in a competition experiment. 500 nM Cam2 was pre-incubated with 10 µM oligoadenylates of different species (cA2, cA3, cA4, or cA6) or with a tri-nucleotide of different composition (cGAA). After pre-incubation with the cold cyclic oligonucleotides, radiolabelled cA3 was added, followed by an EMSA. This experiment showed that labelled cA3 was bound by Cam2 in preference to a large excess of any other cyclic nucleotide species tested (**Figure 2C**). In the experiment with a large excess of cold cA3, no retarded species corresponding to the radiolabelled ligand–protein complex was observed and all [^32^P]-cA3 signal was observed to migrate freely within the gel, showing up as a dark cloud at low molecular weights. In contrast, when Cam2 was preincubated with radioactive cA3, no observable amount of radioligand was displaced by any oligonucleotide species at a 100-fold molar excess, consistent with high affinity binding (**SI Figure 2A**). We also tested whether Cam2 could degrade cA3 but did not observe any evidence of ring nuclease activity (**SI Figure 2B**).

**Figure 2.**
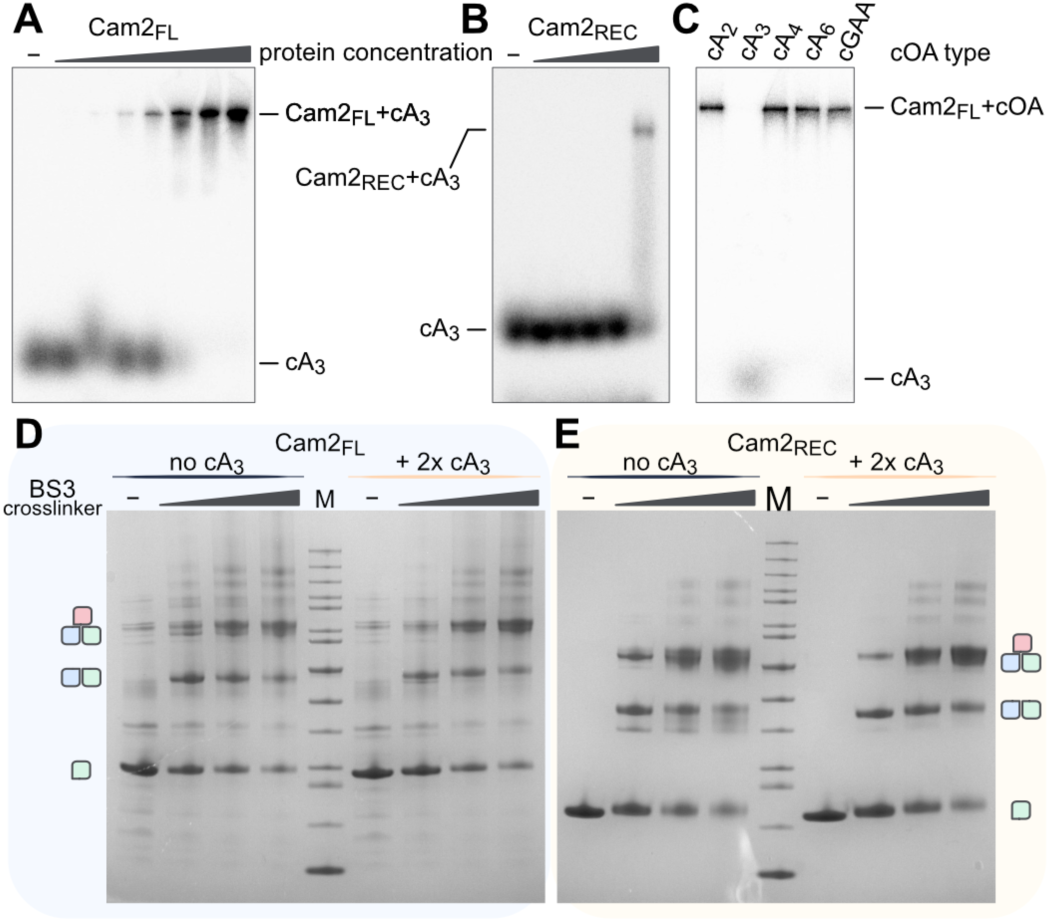
**Cam2 binds cA3 and forms a trimeric assembly**. **A)** An EMSA of full-length Cam2 shows high affinity binding to cA3 in a concentration series experiment. **B)** The same experiment as in A) but with the REC domain only construct of Cam2 shows a much weaker binding of cA3 to only the soluble domain. **C)** Competition with different cyclic oligonucleotides showed a high cA3 selectivity. **D)** SDS-PAGE of a cross-linking experiment of full length Cam2, demonstrating the cA3-independent trimerisation of Cam2. **E)** The same as in D) but for the Cam2 REC domain construct.

With this knowledge, we used chemical cross-linking to study the oligomeric state of Cam2 in solution in the absence and presence of cA3. For this purpose, Cam2FL or Cam2REC were incubated in the presence or absence of cA3, with or without a molar excess of the cross-linking reagent BS3. Both constructs showed multimerisation when the reaction mixture was analysed by SDS-PAGE, and at higher cross-linker concentrations the most prominent species corresponded to the size of a heterotrimer (**Figure 2D, E**). Whereas trimerisation could already be observed for the full-length membrane protein in detergent (**Figure 2D**), the soluble construct only formed stable assemblies in the presence of the cross-linker. Furthermore, the formation of stable multimers was unaffected by the presence or absence of cA3 under the given experimental conditions, suggesting that cA3 binding was not required for trimerization.

### Cam2 employs a pseudo-REC domain to sense the second messenger cA3

To confirm its defined oligomeric state and to examine its domain architecture, we aimed to elucidate the structure of Cam2. Therefore, the soluble domain construct was expressed and purified to homogeneity. Sitting-drop crystallisation plates were set up using a Gryphon crystallisation robot (Art Robbins Instruments, USA) with protein:mother liquor ratios of 1:1 and 2:1. After approximately 2 weeks, single crystals were observed, harvested with the addition of cryo-protectant, and sent to Diamond Light Source (UK) for automated data collection. To solve the apo structure of *Ac*Cam2REC, the Alphafold3 ^29^ model of monomeric *Ac*Cam2REC was used as search model for molecular replacement. The structure was solved at 1.4 Å resolution to Rwork/Rfree values of 0.18/0.25 (see **SI Table 1**). The structure exhibits a characteristic response regulator receiver-domain (REC) fold ^30^ comprising a central five-stranded parallel beta sheet (β1-β5), which is surrounded by α-helices (αE-αH) (**Figure 3A**). Further evidence that Cam2 uses a REC-like domain ^31^ for second messenger binding came from the top hits of the Foldseek ^32^ and DALI ^33^ structural similarity searches (**Figure 3B, C** and **SI Figure 3**). The lack of diagnostic conserved residues for phosphoryl transfer suggests Cam2 is a member of the pseudo-receiver (PsR) domain family ^34^. This is a domain architecture that has not previously been linked to CRISPR antiphage systems.

**Figure 3.**
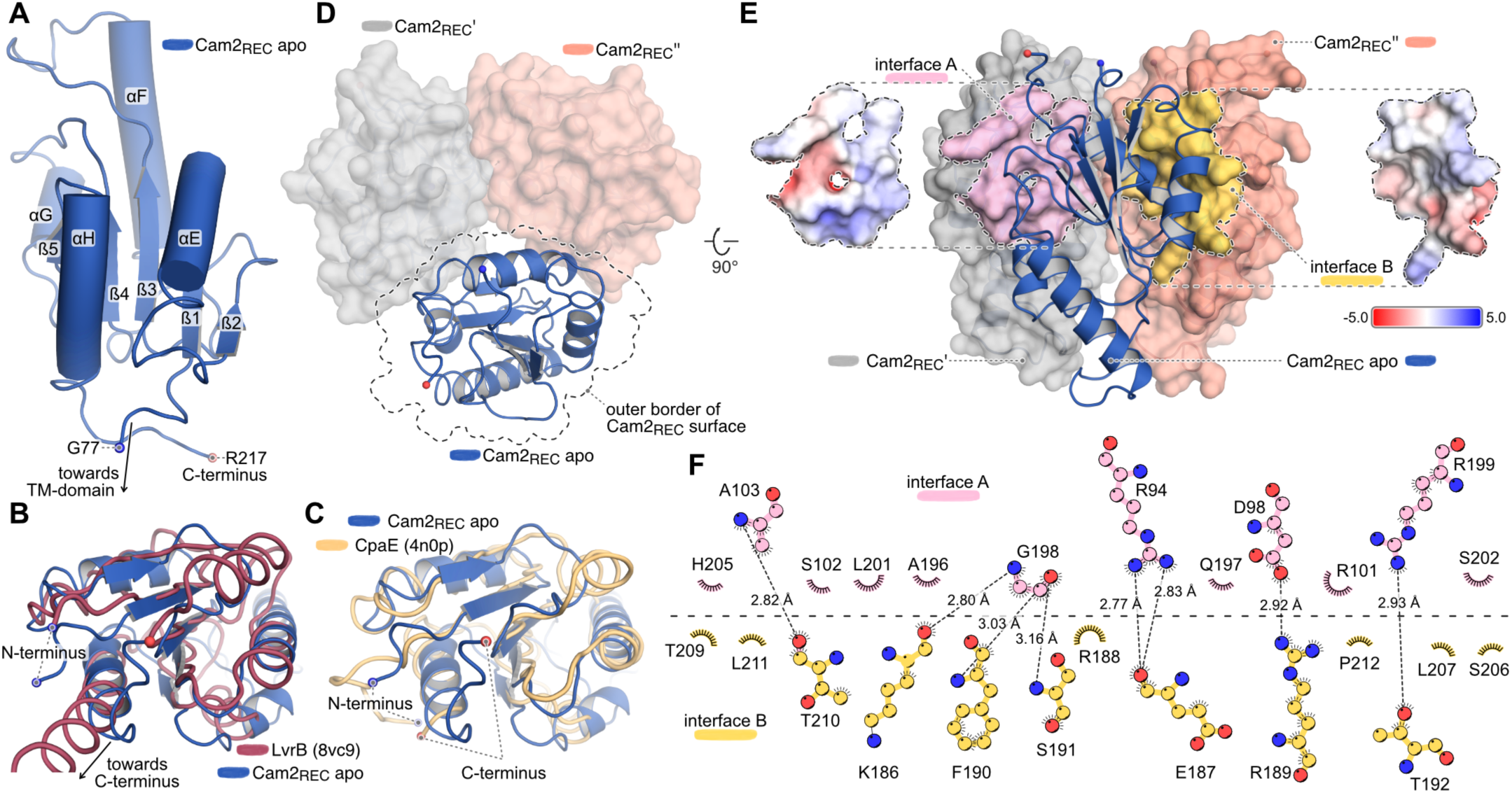
REC-domain structure of the Cam2 soluble domain. **A)** The structural architecture of Cam2REC [77-217]. B) Superposition of Cam2REC (royal blue) and LvrB (wine red), a receiver domain from a two component signal transduction system (TCS) from pathogenic *Leptospira* ^35^. The structures align with an rmsd of 2.9 over 106 residues. C) Superposition of Cam2REC (royal blue) and a pseudo-receiver (PsR) domain from the pilus assembly protein, CpaE (light orange), from *Caulobacter crescentus*. The structures align with an rmsd of 2.8 over 107 residues. D) Trimeric assembly of Cam2. E) The trimerisation interfaces A and B are located at the upper half of the REC domain and are mainly electrostatic interactions. The interfaces A and B are highlighted and external patches show their electrostatic surface potential. F) DimPlot ^36^ diagram to show the interacting amino acids in detail. The color scheme was adapted from E).

The structure contained only one monomer within the asymmetric unit. Applying the symmetry operations 01000000 and 020000000 (Seitz notation), generated Cam2REC’ and Cam2REC’’, respectively. These three, symmetry related monomers then built up a trimeric biological assembly (**Figure 3D**). The trimerisation interfaces A and B mainly involve electrostatic interactions (**Figure 3E**). Hydrogen-bond interactions were observed between peptide backbone and side chain, as well as between side chain and side chain and backbone and backbone (**Figure 3F**). In addition, some hydrophobic interactions could be identified.

### Binding of cA3 in a cup-like orientation results in a conformational tightening of the Cam2 trimer around the second messenger

To determine the structure of cA3-bound *Ac*Cam2REC, the protein was incubated with a 1.2-fold molar excess of cA3, and this solution was used to set up sitting-drop crystallisation plates. Crystals were harvested with additional 35 % glycerol as cryo-protectant and were sent to Diamond Light Source (UK) for automated data collection. We used our *Ac*Cam2REC apo structure as search model for molecular replacement. Most datasets exhibited either a hexagonal P6_3_ or trigonal H32 space group, containing either one or two Cam2 monomers within the asymmetric unit of the crystallographic unit cell. However, identified one dataset with a low-symmetry P121 space group containing six protein monomers within the asymmetric unit. Despite its slightly lower resolution, we chose this lower-symmetry dataset for model building because the two trimeric assemblies better represented the biologically relevant species (**SI Figure 4A**). For all data sets we observed significant difference electron density in the centre of a Cam2 trimer that accomodated a 3’-5’-linked cA3 molecule in an unusual cup-like conformation (**Figure 4A**, **B**). Furthermore, we identified spherical density at the transition region where the soluble and transmembrane domain would be connected for the full-length protein. We modelled a metal ion that is coordinated by one histidine residue (H205) per chain and a water molecule at the bottom (**Figure 4A**, **B**).

**Figure 4.**
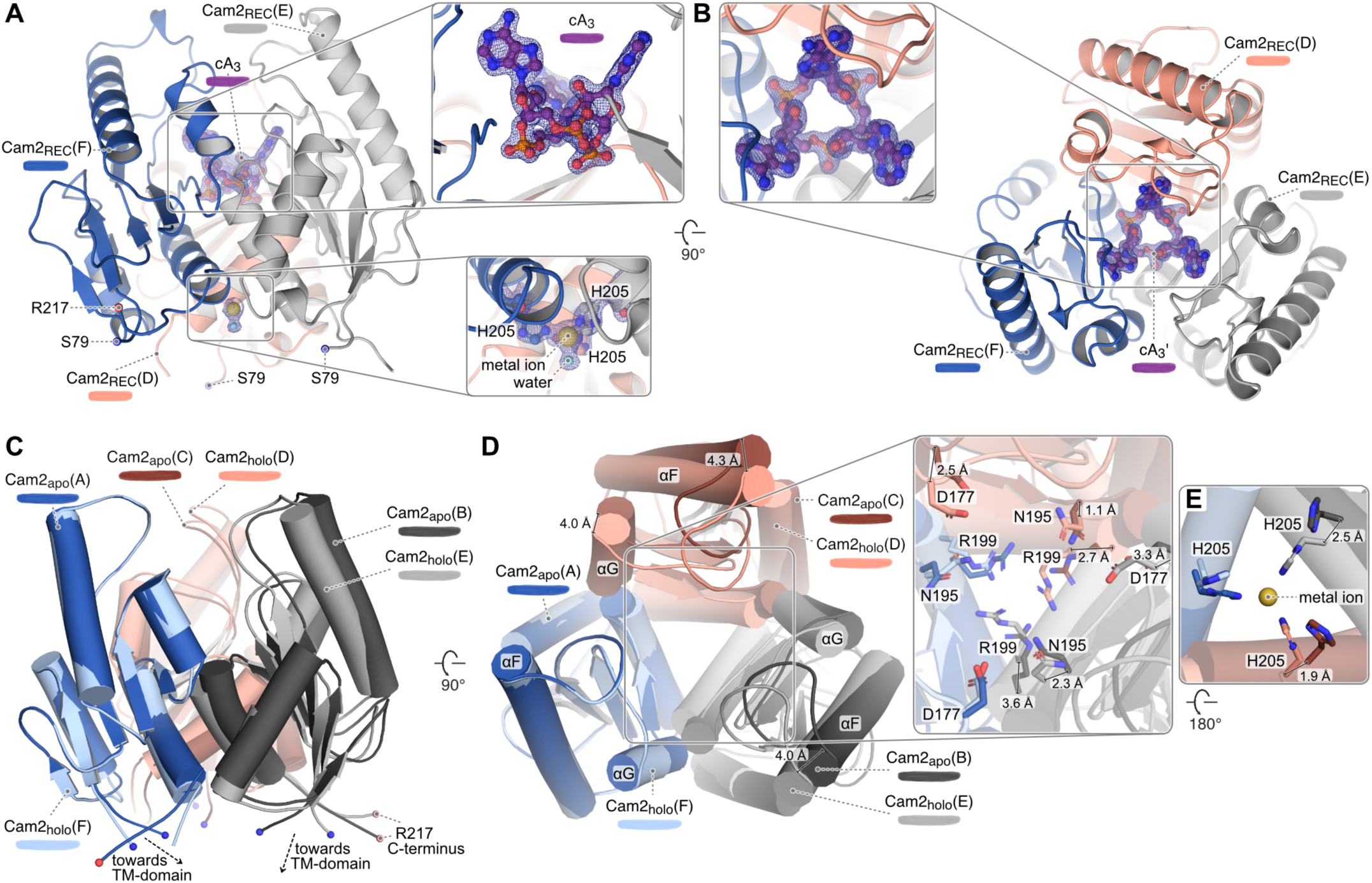
The Cam2 trimer binds one cA3 molecule in a cup-like conformation. **A)** The side view of one Cam2REC trimer with electron density at its centre that accomodates one cA3 molecule in a cup-like conformation. Density at the transition region between soluble and transmembrane domain was modelled as a histidine-coordinated metal ion. Each Cam2 chain and cA3 are shown in different colors as indicated. **B)** The same as in A) but showing the top view of the same Cam2REC trimer. This view shows cA3 in the centre of the trimeric protein with each adenosine base oriented towards one subunit. **C)** Superposition of the *Ac*Cam2REC apo (darker colours) and holo (lighter colours) trimer structures. Chains Cam2apoA (royal blue) and Cam2holoF (lightblue) have been aligned onto each other with an rmsd of 0.317 over 109 C-α atoms. **D)** Same as in C) but the structure was rotated by 90° as indicated. The shifts of C-α atom positions in helices αF and αG have been measured and are annotated. The patch on the right-hand side shows a magnification of the residues involved in ligand binding. C-α atom shifts are annotated. **E)** on the backside of the structure shown in D), the αH helix also moved inwards. This view is rotated by 180° compared to D).

The ligand-binding pseudoreceiver domain coordinates the second messenger cA3 through multiple electrostatic interactions. For each chain both Nη atoms of a conserved arginine residue (R199) form hydrogen bonds with two neighbouring phosphate groups at the bottom of the cup-like cA3 structure (**Figure 4A, SI Figure 4B**). One phosphate per chain is furthermore coordinated by the α-amino groups of A196 and N195. The side chain of the highly conserved asparagine 196 also forms hydrogen bonds to the 2’-OH group of the ribose moiety and to N7 of the purine ring moiety of a neighbouring AMP subunit (**SI Figure 4B**, **C**). Hydrogen bonds to the top of the purine ring come from L175 (coordinating N6 and N1 via its backbone carboxy- and amino groups) and D177 (coordinating the primary amino N6). These residues are part of a loop bridging ß4 and αG (compare **Figure 3A**) and encloses the ligand like a lid upon binding (**SI Figure 4D**) forming a fully closed ligand binding pocket (**SI Figure 4E**). Furthermore, we observed that the αH helix dipole was oriented with its partially positive N-terminus ^37^ pointing towards the negatively charged phosphate groups, resulting in an additional attractive force to further stabilise the complex.

Comparing the structures of Cam2 in its apo and ligand-bound state, we observed only minor conformational changes within one chain (**SI Figure 4F**), meaning that each monomer moves as a rigid body. However, ligand binding led to significant structural rearrangements of one monomer with respect to both its neighbours in the biological assembly (**Figure 4C, D** and **SI Movie 1, 2)**. The tightening of the soluble domain of Cam2 around the activating ligand is predicted to cause movement in the membrane domain arrangement of the trimer.

**cA3 binding to Cam2 results in compromised membrane integrity *in vivo* and *in vitro*.**

To investigate whether activation by cA3 binding affects membrane integrity, we combined our plasmid challenge assay with fluorescence microscopy. We used a liquid culture of *E. coli* C43 (DE3) cells expressing *Mm*Cam2 and an active *Mtb*Csm1-5 complex, as well as *Mtb*Cas6 and either a targeting (TetR) crRNA or a non-targeting (pUC) crRNA sequence. After 2 h of expression, the cells were resuspended in PBS buffer. Then, SYTO 9 Green (2.5 µM) and Nile Red (50 ng*ml^-1^) fluorescent dyes were added to the suspension, followed by fluorescence microscopy. We observed that, in the absence of cA3, around 90 % of cells were stained with the DNA dye SYTO 9 Green, but only 7 % were stained with the lipid dye Nile Red (**Figure 5A, B**). In contrast, when Cam2 was activated, Nile Red staining efficiency increased to 91 %, with more than 99% of cells stained with SYTO 9 Green (**Figure 5A, C**). These results demonstrate that Cam2 activation drastically increases the membrane permeability for Nile Red. While the hydrophobic dye is unable to cross the LPS outer layer of the Gram-negative *E. coli* cells effectively when Cam2 is inactive, activation of the membrane effector changes this scenario, as Nile Red could overcome the LPS barrier and gain access to hydrophobic membrane environments as observed previously ^38^. For cells expressing only the soluble domain of *Mm*Cam2, *Mm*Cam2REC, the Nile Red staining efficiency did not change in the presence or absence of cA3 (**SI Figure 5A-C**).

**Figure 5.**
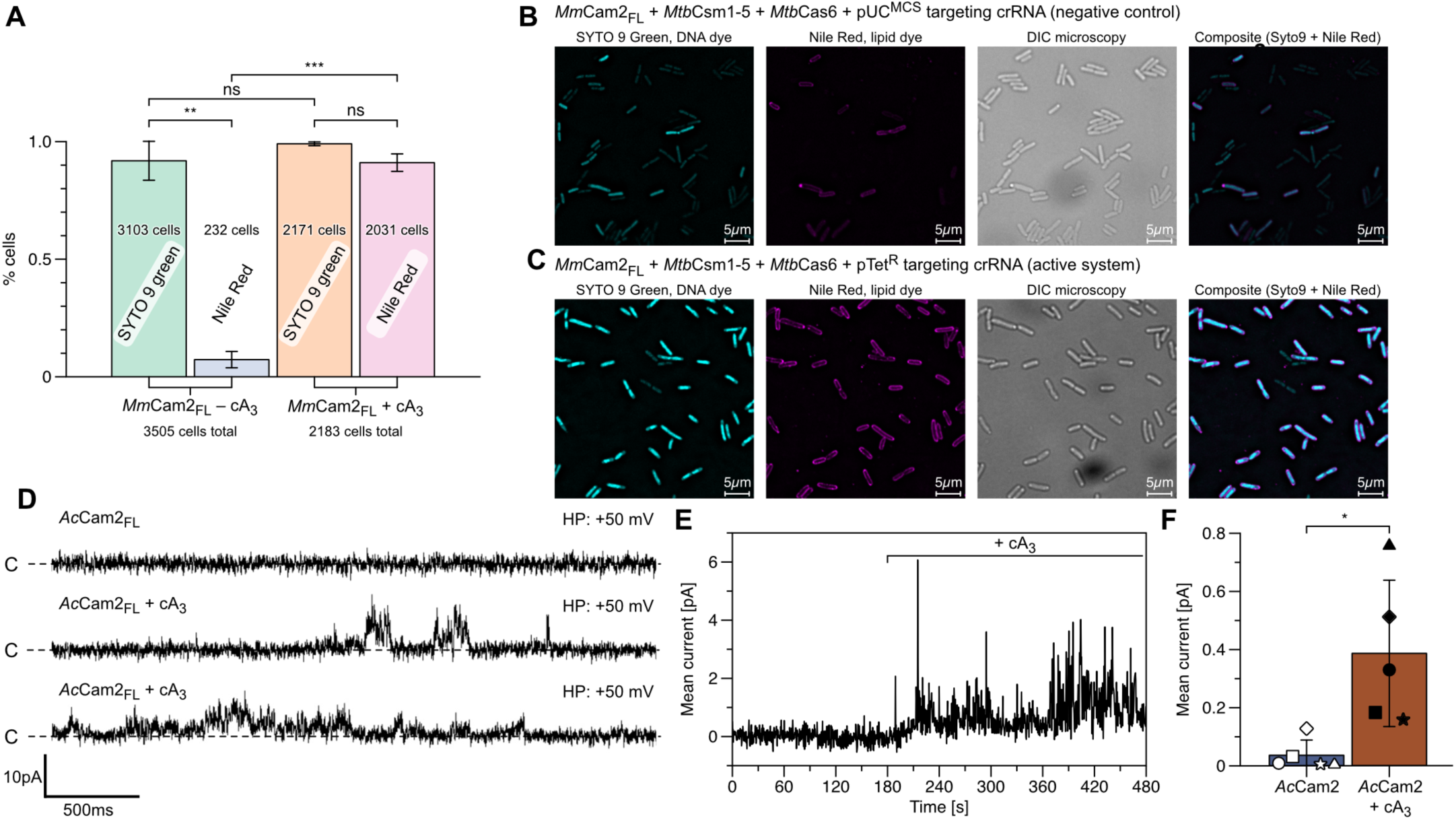
Cam2 activation affects the membrane integrity *in vivo* and *in vitro*. **A)** The bar chart illustrates the percentage of cells stained with SYTO 9 green and Nile Red. All cells expressed a functional *Mtb*Csm system and Cam2. While the sample cells produced cA3 due to a matching crRNA (right), the negative control (left) used a mismatching crRNA and therefore no cA3 was produced. The error bars depict the standard deviation from n=3 individual biological replicates. A two-tailed t-test was used to determine the statistical difference between DNA-staining and membrane-staining of the same sample, and a t-test with unpaired, unequal variance was used to compare the same staining but for different samples. The significance is shown above the bars (p≥0.05 – ns; 0.01≥p<0.001 – **; 0.001≥p – ***). B) Examples of original microscopy images used to count the total amount of cells (from DIC image), the Nile Red stained proportion, or the SYTO 9 Green stained proportion. Green fluorescent cells are coloured cyan and red fluorescent cells coloured magenta. The cells express all components required for an immune response activation, but crRNA and target sequence do not match, therefore Cam2 was not activated. C) The same as in B) but for cells with an active system. D) Representative recording of CHAPS-purified *Ac*Cam2 in DPhPC bilayers in symmetrical 210 mM CaCl2 under voltage-clamp conditions, before (top trace) and after 150 s (middle) and 210 s (bottom trace) after addition of 4.7 µM cA3. Holding potential (HP) is indicated. C indicates the closed channel level. All traces are from the same recording. E) Noise analysis trace of Cam2 recording shown in C, with cA3 added at 180 seconds. F) Combined noise analysis of Cam2 recordings showing total mean current (pA) before and after cA3 addition (n=5). Error bars show standard deviation. Data points from the same recording were plotted using the same shape.

To analyse the effect of Cam2 activation in planar lipid bilayers, we purified *Ac*Cam2 in *3-[(3-cholamidopropyl)dimethylammonio]-1-propanesulfonate* (CHAPS) detergent and reconstituted the protein into *1,2-diphytanoyl-sn-glycero-3-phosphocholine* (DPhPC) bilayers under voltage-clamp conditions. In symmetrical solutions of 210 mM CaCl2, 10 mM HEPES, pH 7.2, where *Ac*Cam2 had incorporated into the bilayer, subsequent addition of 4.7 µM of cA3 resulted in a significant increase in *Ac*Cam2 activity (**Figure 5D-F**). Following addition of cA3, we observed fast and flickering gating events with sojourns in multiple open state levels. Once activated by cA3, *Ac*Cam2-mediated current fluctuations never returned to the closed state level. These high activity, rapid transient gating events made it difficult to assess a single open state level with confidence. We therefore used noise analysis to assess the increase in the average mean current mediated by *Ac*Cam2 following activation by the addition of cA3. Noise analysis showed there was a significant increase in the average mean current following the addition of cA3 compared to *Ac*Cam2 alone (average mean current increased from 0.037 pA +/- SD to 0.387 pA +/- SD, p=0.034, n=5). cA3 was unable to mediate current activity in the absence of *Ac*Cam2. Addition of cA3 to empty bilayers, without *Ac*Cam2 incorporation, resulted in no net change in current from zero baseline (**SI Figure 5D, E**).

## Discussion

Most type III CRISPR systems use CARF- or SAVED domains for second messenger binding ^9^, and more than 80 % of described effector families are activated by cA4 ^8^. In recent years, an increasing number of type III CRISPR-associated membrane effectors have been studied, the majority binding cA4 ^13,14,19–21,39^.

In this study, we described a cA3-activated CRISPR type III membrane effector that employs a pseudo-receiver (PsR) domain. This unusual combination of a second messenger sensing PsR-domain and transmembrane domain represents a previously unrecognised integration of a widespread bacterial signalling component into a primary immune effector. This is particularly notable given the exceptional abundance of receiver domains in bacterial proteomes ^34^. While REC domains typically constitute the N-terminal part of response regulators, which activate the C-terminal effector domain through phosphorylation-induced structural rearrangements ^40–42^, Cam2 uses a C-terminal receiver-like fold that lacks the conserved aspartate residues found in canonical REC domains. Instead, it appears to activate the N-terminal TM domain through cA3-induced conformational changes. Although canonical REC domains are primarily characterised as phosphorylation-dependent signalling modules, some ligand binding PsRs have been reported, of which the hybrid histidine kinase ShkA is the only representative that binds to cyclic nucleotides ^43^. In the crystal structure of the *Caulobacter vibrioides* ShkA PsR, its ligand c-di-GMP binds to the same region where cA3-binding is observed for Cam2 (**SI Figure 6**). However, the orientation and coordination of the ligands differ significantly, and in the case of ShkA, ligand binding does not occur at the centre of a multimer but rather is surface exposed. Interestingly, the ligand-binding site includes residues within the αH–ß5 region that contribute to dimerisation in several major response-regulator families ^34^. The observed trimeric assembly, as well as its direct conjugation to a membrane effector domain, distinguishes Cam2 from receiver-like folds that have been characterised to date.

The modular architecture of second messenger-activated bacterial immune mechanisms enables the generation of diverse sensor-effector combinations through the reuse and exchange of existing protein domains. This diversification may also make it more difficult for bacteriophages to adapt to individual immune mechanisms. Recent studies have demonstrated that this modularity extends beyond second messenger signalling systems. Response regulators of two-component systems are not restricted to their classical role in transcriptional regulation but can also contain a diverse range of enzymatic output domains, including some involved in antiphage defence ^44^. The PpoS/PpoR system in *Marinomonas mediterranea* regulates the expression of both type I-F and type III-B CRISPR-Cas systems, thereby contributing to phage resistance ^45^. Furthermore, the recently characterised Detocs system uses a phosphotransfer cascade to activate a response regulator fused to an ATP nucleosidase effector, resulting in nucleotide depletion upon phage infection ^46^. Similarly, the Hercules defence system combines a two-component signalling module with restriction-modification components and an HNH nuclease ^47^. Another example of the diversification of regulatory domains was reported among Shedu homologues, a family of bacterial immune nucleases. A recent study identified 79 distinct N-terminal regulatory domain types associated with the conserved nuclease domain, including phosphoreceiver domains ^48^.

In contrast to these examples, Cam2 does not rely on a canonical phosphorylation-dependent signalling cascade. Instead, it directly employs a receiver-like fold as a cyclic oligonucleotide sensor, coupling cA3 recognition to the activation of a membrane-associated effector. Thus, Cam2 expands the functional repertoire of receiver-like domains beyond their established roles in two-component signalling and provides a distinct example of their integration into bacterial immunity.

While cOAs in CARF- and SAVED-related sensor domains predominantly adopt a planar geometric arrangement ^9,49^ we found cA3-binding in Cam2 in a cup-like conformation similar to that of cA4 in the type III membrane effectors Csx23 and Cap1 ^14,19^. Among the structurally characterised cA3-binding domains from CBASS and CRISPR systems ^10,16,27,50,51^, we found no comparable ligand conformation. However, a similar cup-like geometry has been observed in the phage-encoded cOA-sponge protein Acb2 ^52^.

Our experiments do not allow us to differentiate between induced programmed cell death (Abortive infection, Abi) and cell dormancy (metabolic pause). An effective “off-switch” would be particularly important in the latter case, since cellular recovery requires the activation signal to be terminated. CRISPR systems typically encode an intrinsic or extrinsic “off-switch” ring nuclease that allows bacterial cells to revert to their pre-infected state once the infection has subsided ^53–57^. However, Cam2 lacks intrinsic ring nuclease activity, and bioinformatic analysis did not identify an associated extrinsic ring nuclease in operons encoding Cam2 ^8,56^. Although this suggests Cam2 does not operate with an “off-switch”, this may simply be a reflection of the limited dataset available.

Ion conductivity through pore formation has been proposed as a likely mechanism underlying membrane depolarisation by Csx23, Cap1, and Chp1. Here, we provide direct evidence for ion-conducting activity by a CRISPR-associated membrane effector, measuring a current across artificial lipid bilayers upon Cam2 activation *in vitro*. Similar measurements have also been reported for the CBASS membrane effector Cap14 ^58^. Although we were unable to resolve a pore structure, these results support a model in which activation of Cam2 leads to the formation or opening of an ion-conducting pore-like structure. We propose that the conformational contraction of the PsR domains is transmitted to the transmembrane helices, allowing ion flow across the membrane. Whether this involves the formation of a defined pore or a more transient rearrangement of the transmembrane helices remains to be established.

### Working hypothesis of Cam2 as a part of type III CRISPR immunity

Taking all observations into account, we hypothesise that Cam2 is activated when the type III CRISPR complex senses phage transcripts, inducing the production of cA3 from ATP. Binding of cA3 to the trimeric membrane effector induces a conformational contraction of the ligand-binding PsR domain and we propose that these conformational changes are transmitted to the transmembrane helices, ultimately disturbing membrane integrity. Disruption of the bacterial membrane is associated with ion and metabolite leakage, disruption of osmotic and turgor homeostasis, and loss of the proton motive force ^59–61^. Dissipation of the proton motive force can impair ATP synthesis and other membrane-dependent processes, while perturbation of membrane and turgor homeostasis can compromise cell envelope maintenance and growth ^61,62^. Taken together, these events provide a plausible mechanistic basis for growth arrest as the final result of Cam2 activation.

## Methods

### Cloning and site-directed mutagenesis

The *cam2* gene (UniProt ID: E6KR34) was ordered as a codon-optimized gBlock from Integrated DNA Technologies (IDT, Coralville, Iowa, USA) with flanking restriction sites. After digestion with NdeI and BamHI the gBlock was ligated into a pEHisTEV vector resulting in an expression construct with uncleavable, C-terminal His6-tag. Soluble constructs were cloned by PCR amplification of the C-terminal domain (residues 77-217, both inclusive) and the primers were designed to include restriction sites. Two different constructs were cloned, one with N-terminal, cleavable His8 V5 sequence and one with uncleavable C-terminal His6 tag. Both constructs were ligated into pEHisTEV for protein expression. Site-directed mutagenesis was carried out according to published protocols ^63^.

### Plasmid challenge assay

*E. coli* BL21 Star™ (DE3) cells or *E. coli* C43 (DE3) cells were transformed with MtbCsm1-5 (Csm interference genes cas10, csm3, csm4 and csm5 from *M. tuberculosis* and csm2 from *M. canettii*) and pCRISPRTet^R^ (*M. tuberculosis* cas6 + tetracycline-resistance gene targeting CRISPR array) or pCRISPRpUC^MCS^ (*M. tuberculosis* cas6 + pUC multiple cloning site targeting CRISPR array). Fresh, individual transformants were used to prepare chemically competent cells. For every different condition, 50 ng of a pRATDuet plasmid encoding the effector protein was added to one 100 µl aliquot of competent cells, these were then incubated on ice for 25 min before being heat-shocked at 42 °C for 1 min. The cells were placed on ice for 2 min before the addition of 500 µl LB media and subsequent incubation at 37 °C and 220 rpm shaking for 2.5 h. Finally, 3 µl drops of a 10-fold dilution series were applied onto selective LB agar plates containing a final concentration of 0.2 % (w/v) of β-Lactose and 0.2 % L-(+)-Arabinose each for protein induction. The plates were incubated at 37 °C for 22 h and imaged in a Gel imaging system.

### Expression and purification of full-length Cam2

For recombinant expression of full-length Cam2, the plasmid DNA was transformed into chemically competent *E. coli* C41 (DE3) cells. The cells were then grown at 37 °C and 180 rpm shaking overnight in LB media containing 50 µg/ml Kanamycin to a high cell density. The next day, 10 ml of this preculture were used to inoculate 1 l of LB media (including 50 µg/ml Kanamycin) and the cell suspension was grown at 37 °C and 180 rpm shaking. When the OD_600_ reached 0.5-0.8, protein expression was induced by addition of 0.2 mM IPTG and the cells were incubated at 16 °C, 180 rpm for 22 h. The cells were collected by centrifugation at 5000 rcf, 10 °C for 25 min, the pellet was flash frozen in liquid nitrogen and stored at −70 °C until further use.

The cell pellet was resuspended in 5x volume of lysis buffer (50 mM HEPES, 250 mM NaCl, 10% glycerol, pH 7.5) including c0mplete protease inhibitor (Roche) and cells were lysed by sonication at Amplitude Am = 15 µm for 5 times 1min while kept on ice. The suspension was centrifuged at 20000 rcf, 10 °C for 10 min to remove cell debris and non-lysed cells, the supernatant was decanted to fresh centrifuge beakers, and membranes were collected by centrifugation at 40000 rpm (rotor: 70Ti), 4 °C, 1.5 h. The membrane pellet was resuspended in ice-cold DDM extraction buffer (50 mM HEPES, 250 mM NaCl, 5 % glycerol, 10 mM imidazole, pH 7.5, 1 % n-dodecyl-β-D-maltoside (β-DDM or DDM)) for DDM purification or ice-cold CHAPS extraction buffer (50 mM HEPES, 250 mM NaCl, 5 % glycerol, 10 mM imidazole, pH 7.5, 3 % 3-((3-cholamidopropyl) dimethylammonio)-1-propanesulfonate (CHAPS)) for CHAPS purification. The mixture was incubated at 4 °C and slow mixing overnight. To remove the insoluble fraction, the mixture was centrifuged at 40000 rpm (rotor: 70Ti), 4 °C, 45 min and the supernatant was filtered through a 0.45 µm syringe filter. The protein solution was incubated with Ni^2+^-NTA beads for 2 h at 4 °C and slow mixing. Ni^2+^-affinity chromatography was carried out on a gravity flow column, the flow-through was discarded and the beads were washed with 200 ml wash buffer (50 mM HEPES, 250 mM NaCl, 5 % glycerol, 20 mM imidazole, pH 7.5, 0.05 % β-DDM (or 1 % CHAPS)). Bound protein was eluted from the beads in 1.5 ml fractions using elution buffer (50 mM HEPES, 250 mM NaCl, 5 % glycerol, 250 mM imidazole, pH 7.5, 0.05 % β-DDM (or 1 % CHAPS)) and concentrated to a final volume of 4 ml using a 10 kDa MWCO Amicon. The protein solution was loaded onto a Superdex 200 10/300 gel filtration column for size exclusion chromatography SEC Buffer (20 mM HEPES, 150 mM NaCl, 5 % glycerol, pH 7.5, (or 1 % CHAPS)) on an ÄKTA chromatography system. Protein containing fractions were pooled, concentrated, flash frozen in liquid nitrogen and stored at −70 °C. After each purification step, the purity was checked by SDS-PAGE.

### Expression and purification of the soluble domain of Cam2

For recombinant expression of Cam2REC, the plasmid DNA was transformed into chemically competent *E. coli* C43 (DE3) cells. The cells were grown overnight at 37 °C and 180 rpm shaking in LB media containing 50 µg/ml Kanamycin to a high cell density. The next day, 10 ml of this preculture were used to inoculate 1 l of LB media (including 50 µg/ml Kanamycin) and the cell suspension was grown at 37 °C and 180 rpm shaking until the OD600 reached 0.5-0.8. protein expression was induced by addition of 0.4 mM IPTG and the cells were incubated at 25 °C, 180 rpm for 3 h. The cells were collected by centrifugation at 5000 rcf, 10 °C for 25 min, the pellet was flash frozen in liquid nitrogen and stored at −70 °C until further use.

The purification strategy was similar to that of full-length Cam2, but slightly different buffers were used. The lysis buffer contained 50 mM Tris, 500 mM NaCl, 10 mM imidazole, 10 % glycerol, pH 8.0. for Ni^2+^-affinity chromatography, wash buffer (50 mM Tris, 500 mM NaCl, 30 mM imidazole, 10 % glycerol, pH 8.0) and elution buffer (50 mM Tris, 500 mM NaCl, 500 mM imidazole, 10 % glycerol, pH 8.0) were used. For size exclusion chromatography a Superdex 200 16/600 gel filtration column and SEC buffer (50 mM Tris, 50 mM NaCl, pH 8.0) were used. Fractions containing pure C-terminally tagged Cam2REC were pooled, frozen in liquid nitrogen and stored at −70 °C. For the N-terminally tagged construct, protein containing fractions were pooled after the first SEC and TEV cleavage was carried out by incubating the protein solution overnight at 4 °C with TEV-protease at a Cam2:TEV ratio of 50:1. Subsequently, the protein solution was run on an Superdex 200 16/600 gel filtration column, coupled with a HisTrap HP 5 ml Ni^2+^-affinity chromatography column to remove the TEV protease and uncleaved Cam2REC. Fractions containing pure protein were pooled, frozen in liquid nitrogen and stored at −70 °C. SDS-PAGE was used to check the presence and purity after each purification step.

### Electrophoretic mobility shift assay

The electrophoretic mobility shift assay (EMSA) was carried out as described previously ^14^. In short, the radioligand [^32^P]-cA3 was produced *in vitro* from [^32^P]-ATP by a cA3-specific minimal CRISPR polymerase mCpol from the *Cylindrospermum stagnale* type II Panoptes system ^28^. The first EMSA experiment used 100 nM [^32^P]-cA3 and increasing concentrations of Cam2FL (0 nM, 1.2 nM, 4.9 nM, 20 nM, 88 nM, 312 nM, 1250 nM, 5000 nM) in 50 mM HEPES, pH 7.5, 150 mM NaCl, 0.1% β-DDM, 10% glycerol. For binding of cA3 to Cam2REC, 100 nM and 1 µM [^32^P]-cA3 were mixed with each increasing concentrations (0 nM, 4 nM, 20 nM, 100 nM, 500 nM 2500 nM) of Cam2REC in 35 mM HEPES, pH 7.5, 150 mM NaCl, 10 % glycerol. For the competition experiment, 500 nM Cam2FL was incubated with 10 µM of one of five different cold cOAs (cA2, cA3, cA4, cA6, cGAA), before 100 nM [^32^P]-cA3 was added to the preincubated samples in 30 mM HEPES, pH 7.5, 90 mM NaCl, 10 % glycerol, 0.03% β-DDM.

The different Protein–radioligand mixtures were incubated for 10 min before Native Gel Sample Loading Buffer (Invitrogen) was added to a final concentration of 0.005 %. All samples were run on 6 % acrylamide gels (29:1 acrylamide:bis-acrylamide) in TBE buffer for 2 h at 200 V. All gels were imaged by exposure to a phosphor storage screen (Cytiva).

### Chemical cross-linking of Cam2

First, a buffer exchange was carried out for Cam2REC using a PD10 desalting column to 20 mM HEPES, 150 mM NaCl, 5 % glycerol, pH 7.5 to remove Tris, which can react with the cross-linker. The reaction mix contained 40 µM Cam2 (full length or REC) and four different BS3 cross-linker concentrations (0 µM, 400 µM, 2000 µM, 4000 µM). The mixture was incubated at 30 °C for 20 min, before SDS sample buffer was added and the sample was incubated at 95 °C for 5 min. The experiment was performed in absence and presence of 80 mM cA3. The samples were analysed by SDS-PAGE.

### X-ray crystallography

For crystallisation of cA3-bound a 1.2 mM (∼0.4 mM trimer concentration) solution of untagged Cam2REC was incubated on ice for 45 min with 0.5 mM cA3. To crystallise apo Cam2, a solution of 1.75 mM C-terminally His-tagged Cam2REC was used. Sitting drop crystallization plates with a total drop volume of 0.3 µl (1:1 and 2:1 ratios of protein:mother liquor) were set up using a Gryphon pipetting robot (Art Robbins, US) and commercially available crystallisation screens (Molecular Dimensions, UK). The plates were incubated at 20 °C and crystals were obtained in several conditions after approximately one week of incubation. They were harvested with a cryo-loop using additional 35 % of glycerol as cryo protectant if required, and flash frozen in liquid nitrogen. Automated data collection of diffraction datasets was done at Diamond Light Source (Oxfordshire, UK) beamline I03 with an Eiger2 XE 16M detector at a wavelength of λ = 0.9763 Å and a temperature of T = 100 K.

Diffraction datasets were processed with autoPROC^64^ including indexing, reduction and integration. Both structures were solved by molecular replacement with PHASER^65^ using a monomeric AlphaFold3^29^ model of the Cam2 C-terminal domain as search model. The best individual data sets (condition F6 from the Ligand Friendly screen for Cam2REC apo; condition A8 from the JCSG+ screen for Cam2REC+cA3) were selected for subsequent analyses.

Model building and refinement were performed iteratively using phenix.refine^66^, COOT^67^ and ISOLDE^68^. Model quality was assessed with MolProbity^69^ after each refinement cycle. All figures were prepared in PyMOL.

### Fluorescence microscopy assay

After transformation of a pRATDuet plasmid encoding either *Mm*Cam2FL or *Mm*Cam2REC into the competent cells as used for the plasmid challenge assay, the cells were grown overnight in LB media supplemented with ampicillin (100 µg/ml), spectinomycin (50 µg/ml), tetracycline (10 µg/ml). This overnight culture was used to inoculate fresh LB media containing the same concentrations of the three antibiotics, and the main culture was grown until an OD600 of 0.3-0.5. Expression of the CRISPR system and the effector protein was induced with L-(+)-arabinose and β-lactose at final concentrations of 0.2 % (w/v) each. After 2 h, 1.2 ml of the cell suspension was centrifuged at 4000 rcf for 3 min. Subsequently, the cell pellet was resuspended in 110 µl of sterile PBS buffer. From this suspension, 98 µl were taken and mixed with 1 µl of a 50 µg/ml Nile Red solution (dissolved in DMSO) and 1 µl of a 250 µM SYTO 9 Green solution (dissolved in DMSO), to yield final concentrations of 0.5 µg/ml and 2.5 µM, respectively. All subsequent steps were carried out at room temperature and in the dark.

The cell–dye mixture was incubated for 15 min and 4 µl were applied onto a small 1 % agarose pad on a microscopy slide. A coverslip was placed on top of the agarose pad, and the edges were sealed with Vaseline to prevent dehydration. The slides were viewed and images were recorded on a DeltaVision imaging system (GE Healthcare) using a TRITC bandpass filter (λexcitation = 528 – 556 nm; λemission = 573 – 620 nm) and a FITC bandpass filter (λexcitation = 461– 489 nm; λemission = 501 – 559 nm) for Nile Red and SYTO 9 Green, respectively. Additionally, Differential interference contrast (DIC) images were recorded. For data analysis, a minimum of 4 images per condition and per biological replicate were considered. Using the DIC images, the number of cells was counted manually, then, the cells stained by the two different dyes were counted. Cell counts from all images within each biological replicate were pooled, and the percentage of stained cells was calculated for each biological replicate. For full-length Cam2, data from n=3 individual biological replicates were used to calculate the average percentage and standard deviation. To assess whether the difference between Nile Red staining and SYTO 9 Green staining of the same sample was significant, a two-tailed, paired t-test was computed. Differences between samples (active system vs. negative control) were assessed using a two-tailed Welch’s unpaired t-test. P values of p>0.05 were considered as not significant (n.s.), 0.05≥p>0.01 – significant (*), 0.01≥p>0.001 – highly significant (**), and 0.001≥p – extremely significant (***).

### Ring nuclease activity assay

For the ring nuclease activity assay, a 100 µM cA3 solution was incubated with either 10 µM Cam2FL, 10 µM Cam2REC, 0.5 µM Crn4, or without any enzyme in 20 mM Tris, 150 mM NaCl, pH 7.5. After the incubation at 37 °C, 300 rpm for 1 h, the solution was centrifuged at 16000 rcf for 10 min and the supernatant was subsequently filtered through a 3k MWCO filter (Amicon). The flow through was run on an HPLC C18 column and the absorbance was monitored at a wavelength of 260 nm at 40 °C, and a flow rate of 0.3 ml/min. A gradient elution protocol was run starting with 100 % of a 20 mM ammonium acetate solution (pH 8.5) and finishing in 100 % methanol.

### Lipid Bilayer recording, data acquisition and analysis

Sample preparation for lipid bilayer experiments

CHAPS-purified AcCam2 samples were concentrated to ∼200 µM and diluted 1:10 to a final volume of 500 µL in KCl buffer (200 mM KCl, 50 mM HEPES, pH 7.5). Using a Nanosep centrifugal device with 10 kDa Omega membrane (Cytiva, UK) CHAPS-purified AcCam2 samples were spun at 5,000 g for 20 min at room temperature to a final volume of 50 µL. This was repeated three times in total to remove excess CHAPS detergent, before the resulting 50 µL sample was diluted 1:5 to a volume of 250 µL in a sucrose solution (0.4 M sucrose, 5 mM HEPES, pH 7.2) to increase its density.

Purified AcCam2 was incorporated into diphytanoyl-sn-glycero-3-phosphocholine lipid bilayers under voltage-clamp conditions. Current recordings were monitored using the Orbit Mini system (Nanion Technologies, Germany) with 150µM-diameter cavity MECA 4 chips (Ionera Technologies, Germany). A MECA chip was filled with recording solution (210 mM CaCl2, 10 mM HEPES, pH 7.2) and a thin bilayer painted over the cavities using an air bubble dispensed from a 10 µl pipette tip. The lipid stock (Merck Life Science, UK) was 10 mg/ml and dissolved in Octane (Merck Life Science, UK). Capacitance of the painted bilayer was kept between 30 and 40 pF. Stability of the bilayer was tested by holding at +50 mV for 3 min prior to incorporation of Cam2. Following this,10 µL of AcCam2 was added to the buffer contained in the MECA 4 chip and allowed to settle. The buffer was then perfused to remove excess protein from the well. A control period of 3 min was recorded to determine AcCam2 activity in the absence of the activator. 4.7 µM of cA3 in H2O was then added to the chip, without mixing, and a further 5 min period was recorded. Control recordings were carried out by addition of 4.7 µM cA3 to the bilayer in the absence of AcCam2.

Data acquisition and analysis

Data acquisition was carried out using Elements Data Reader version 3.8.23 (EDR3, Elements), at sampling rate 1.25kHz. Clampfit version 11.4.3 (Molecular Devices) allowed visualisation of recorded traces. Noise analysis was performed with WinEDR version 4.2.4 (John Dempster, University of Strathclyde). Current fluctuations across the bilayer were subdivided into multiple segments in time. A record size of 32 was chosen, where each record contains *N* samples. The following formula was used to calculate the mean current for each record:

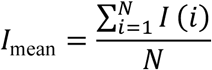

Where *N* is the number of samples in the record and *I*(*i*) is the amplitude of the *i*th current.

The mean current for each segment was plotted as a function against time.

Data is expressed as mean data ± standard deviation. A Student’s paired, two-tailed *t* test was used for the comparison of mean average currents before and after addition of cA_3_ to Cam2 in a bilayer. A *P* value of <0.05 was found as significant.

## Data availability

The crystal structures presented in this study have been uploaded to the protein structure database (PDB) with the deposition IDs 31DU (https://doi.org/10.2210/pdb31du/pdb) and 31DV (https://doi.org/10.2210/pdb31dv/pdb) for apo *Ac*Cam2REC and cA3-bound *Ac*Cam2REC, respectively. All raw files from fluorescence microscopy experiments are available at https://doi.org/10.17630/43323140-bb28-4064-a906-4a09c7ae80f0

## Author contributions

NiS performed experiments, analysed data and wrote the original draft of the manuscript. BJB performed the lipid bilayer electrophysiology experiments and analysed the data with SJP. SaG performed the electrophoretic mobility shift assay. ShG designed and cloned the initial Cam2FL construct. NiS and MFW conceived and designed the study and prepared the final version of the manuscript with input from all authors.

## Disclosure and competing interest statement

The authors declare no competing interest.

## Acknowledgements

This project was funded by a European Research Council Advanced Grant (REF **101018608**) and a grant from the Biotechnology and Biological Sciences Research Council (REF BB/Z517240/1) to MFW. NiS is grateful for funding by an EMBO postdoctoral fellowship (grant number ALTF 410-2025). We thank Haotian Chi, Steven McMahon and Peter Wotherspoon for helpful discussions and training.

